# How fast can mitochondria adjust? Acclimation rate as a constraint on mitochondrial function under environmental change

**DOI:** 10.64898/2026.12.07.772069

**Authors:** Francisco Ruiz-Raya, Pat Monaghan, Neil B. Metcalfe

**Affiliations:** School of Biodiversity, One Health and Veterinary Medicine, Graham Kerr Building, University of Glasgow, Glasgow G12 8QQ

**Keywords:** *Gasterosteus aculeatus*, mitochondrial plasticity, acclimation rate, oxidative phosphorylation, proton leak, thermal variability, three-spined stickleback

## Abstract

How quickly organisms can adjust their physiology to changing environments is as ecologically important as how much they can adjust. Acclimation —phenotypic adjustment in response to changes in abiotic variables— is rarely characterised in terms of rate, yet slow acclimation can leave individuals physiologically mismatched even when plasticity capacity is high. Mitochondria are a key locus for such adjustments: their processes underpin organismal energy metabolism, and their temporal dynamics may determine the rate at which physiological adjustments are expressed at higher levels of biological organisation. Here, we quantified both the rate and capacity of thermal acclimation of mitochondrial respiratory traits in isolated axial skeletal muscle mitochondria of three-spined sticklebacks (*Gasterosteus aculeatus*) as a tractable model. We tracked oxidative phosphorylation capacity (OXPHOS) and proton leak (LEAK) over 21 days following transfer from 12°C to 21°C. Fitting exponential relaxation models yielded trait-specific acclimation rate constants (λ). LEAK acclimated significantly faster than OXPHOS (λ = 0.252 vs. 0.139 d⁻¹; half-times of ∼2.8 and ∼5.0 days), whereas OXPHOS exhibited a greater acclimation capacity. These contrasting acclimation dynamics were accompanied by transient changes in respiratory coupling, a pattern not apparent from endpoint measurements alone. Using these empirically estimated acclimation rates, we ran simulations to assess the consequences of trait-specific acclimation dynamics under hypothetical thermal fluctuations. Under fluctuations with a 10-day period, OXPHOS achieved only approximately 50% of its potential adjustment, while LEAK tracked the same fluctuations substantially more closely. This heterogeneity in acclimation rates among mitochondrial traits creates differences in how closely respiratory processes track environmental fluctuations. Our findings highlight the importance of considering acclimation rate alongside acclimation capacity when assessing physiological responses to thermal variability.

## INTRODUCTION

The capacity of organisms to cope with environmental change depends on both the magnitude and the timescale of their phenotypic adjustments (Bütikofer et al., 2020; Loarie et al., 2009; Peck, 2011). Ectothermic animals, whose body temperature is largely determined by that of the environment, are particularly vulnerable to climate variability (Bickford et al., 2011; Seebacher et al., 2015). Ectotherms can partially buffer temperature changes through physiological adjustments known as thermal acclimation (Angilletta, 2009), thereby maintaining performance across variable conditions (Hoffmann and Sgró, 2011). However, the effectiveness of such plastic responses depends not only on their magnitude but also on their rate of acclimation relative to the rate of environmental change. In rapidly fluctuating environments slow plastic responses may leave individuals transiently mismatched to conditions, even when acclimation capacity is high, due to the time lag (Burton et al., 2022; Dupont et al., 2024). Acclimation rate has nevertheless received less empirical attention than acclimation capacity, and is rarely incorporated into predictions of animal responses to changing environments (Dupont et al., 2024).

The rate of change of a plastic trait is increasingly seen as a distinct, potentially evolvable feature with ecological and evolutionary significance (Dupont et al., 2024). Recent methodological frameworks have emerged that quantify phenotypic plasticity as a dynamic process, explicitly incorporating both the magnitude and rate of adjustments. These allow rate constants to be estimated on a standardized scale independent of the maximum magnitude of any phenotypic change; this approach has revealed significant variation among taxonomic groups in the speed with which they are able to adjust their phenotype (Burton et al., 2021; Einum & Burton, 2022). More recent models estimate rate and capacity jointly, allowing potential trade-offs between them to be evaluated (Burton & Einum, 2024; Einum & Burton, 2025). To date, however, these approaches have been applied almost entirely to whole-organism traits such as metabolic rate or thermal tolerance, for which time-course experiments indicate rapid initial responses followed by slower progression toward full acclimation over hours to days (De Bonville et al., 2025). Whether the same temporal dynamics applies to the subcellular processes that generate whole-organism adjustments has not been directly tested.

A key level at which rate-limited thermal acclimation could operate is the mitochondrion, which integrates environmental information into organismal performance through temperature-sensitive bioenergetic processes linking oxygen and substrate consumption to ATP production and the incidental generation of reactive oxygen species (ROS) (Chung and Schulte, 2015; Iftikar and Hickey, 2013; Pörtner, 2001). Because mitochondrial processes underpin organismal energy metabolism, the rate at which they acclimate could limit the rate at which physiological adjustments are expressed at higher levels of biological organization. Variation in mitochondrial respiratory capacity and coupling efficiency has been associated with variation in thermal tolerance (Chung and Schulte, 2015; Fangue et al., 2009; Loftus and Crawford, 2013). Importantly, the rate of proton leak across the inner mitochondrial membrane is a key determinant of mitochondrial membrane potential, and elevated membrane potential is mechanistically linked to increased ROS production (Miwa & Brand, 2003; Salin et al., 2012). The relative rates at which leak respiration (LEAK) and phosphorylating respiration (OXPHOS) adjust following thermal change could therefore influence both energetic efficiency and the risk of oxidative stress.

Whether mitochondrial adjustments occur rapidly enough to track environmental variability has received little empirical attention, particularly during transient thermal events (Kefford et al., 2022; Morash et al., 2021). This issue is brought into focus by the fact that short-lived heat waves are projected to have much greater adverse impacts on ectotherm populations than steadily increasing mean temperatures (Jørgensen et al., 2022). Most studies so far quantify mitochondrial function at discrete time points, often effectively assuming rapid or near-instantaneous acclimation, potentially overlooking important temporal lags in physiological adjustment (Einum and Burton, 2022). Furthermore, mitochondrial components differ in their regulatory architecture: oxidative phosphorylation (OXPHOS) depends on coordinated changes in protein complexes, membrane structure, and mitochondrial abundance, whereas non-ATP-producing respiration (proton LEAK) is more directly influenced by membrane properties (Bertholet and Kirichok, 2021; Divakaruni and Brand, 2011; Polymeropoulos et al., 2017). This raises the possibility that the rate of acclimation itself is trait-specific even within a tightly integrated physiological system, potentially generating transient functional decoupling among mitochondrial processes.

Here, we quantified trait-specific acclimation rate constants (*λ*) for mitochondrial physiology in the three-spined stickleback (*Gasterosteus aculeatus*), a model species for studying thermal adaptation in freshwater fish (Mottola et al., 2022; Pilakouta et al., 2023; Wuitchik et al., 2022). Fish reared at 12 °C were transferred to a warm but non-stressful temperature (21 °C), and mitochondrial function was then tracked through time during thermal acclimation, using baseline and fully acclimated control groups to parameterize initial (z₀) and asymptotic (z_∞_) trait states. Estimating time-dependent rate constants allowed us to separate acclimation speed from final acclimation level and assess whether mitochondrial components show coordinated or decoupled dynamics. We focused on two key components of mitochondrial metabolism: oxidative phosphorylation (OXPHOS), representing ADP-stimulated respiratory capacity, and proton leak (LEAK), representing non-phosphorylating respiration. We also calculated oxidative control efficiency (OxCE; Koch et al., 2021), defined as the proportion of oxygen consumption contributing to OXPHOS, as an index of mitochondrial coupling.

Building on the conceptual framework that both the rate of, and capacity for, phenotypic plasticity can vary across traits, we tested whether this temporal patterning also extends to subcellular processes. We predicted that OXPHOS would acclimate more slowly than LEAK because OXPHOS depends on structural and transcriptionally mediated adjustments; in contrast LEAK can potentially respond rapidly through changes in membrane-level properties (Divakaruni and Brand, 2011; Fontaine et al., 1996; Hroudová and Fišar, 2013; Kadenbach, 2021). A corollary of this prediction is that OxCE (a derived function of LEAK relative to OXPHOS) should show a transient elevation early in the acclimation period (as LEAK falls before OXPHOS), followed by a delayed decline as OXPHOS approaches its asymptote. To assess ecological relevance, we used empirically derived λ values in simulations of mitochondrial responses under short-duration heatwaves and rapidly fluctuating thermal regimes, testing whether differences in acclimation rate generate transient mismatches between mitochondrial function and environmental variability.

## METHODS

### Fish husbandry

Pre-reproductive adult three-spined sticklebacks (*Gasterosteus aculeatus*) were collected in early March 2024 from the River Kelvin, Glasgow, UK (55°52′29.1″N, 4°16′48.5″W) using dip nets and minnow traps. Stream populations of sticklebacks at mid-latitudes (50–60° N), such as our study population, generally reproduce for 3.5–4 months during spring and summer (April–August) (Ishikawa and Kitano, 2020). Captured fish (N = 200) were transported to the laboratory where they were housed in groups in 80-L tanks with shelter and recirculating UV-sterilized water maintained at 12 °C (the approximate early-season water river temperatures in Scotland; Scottish Government, 2025) and a 12:12 light:dark photoperiod. Fish were fed twice daily with commercial pellet food. Full details of fish collection, transport, and housing are provided in the Electronic Supplementary Material.

### F0 breeding

F0 males in the stock population that expressed nuptial coloration (red throat and blue eyes; Wootton, 1976) were placed individually in 10 l plastic tanks. This pool of mature males was later used to fertilize clutches produced by the experimental females; only males that expressed nuptial coloration were used, and the pool was continually topped up with new mature males from the stock population. From early April, F0 females were assessed visually each day for the signs of readiness to spawn (expanded abdomen and dilated anal papilla; Wootton, 1976); any such females were used for *in vitro* breeding immediately.

In vitro fertilisation (IVF) of clutches followed an established protocol (Barber et al., 2000; Magierecka et al., 2022). For each IVF batch, two sexually mature young males expressing red nuptial coloration and two fully gravid females were selected. Only one clutch per female was used for split-clutch IVF. Males were sacrificed using an overdose of benzocaine anaesthetic, and testes were dissected and placed in Eppendorf tubes with 1 mL of non-activating solution (Fauvel et al., 1999; Mehlis and Bakker, 2014) and homogenised with a disposable tissue grinder. Egg clutches were stripped onto sterile Petri dishes by applying gentle abdominal pressure to anaesthetised females. Each clutch was divided into two subsamples of 20–30 eggs using a fine paintbrush, which were transferred to separate Petri dishes and fertilised independently with sperm from different males. For fertilisation, 500 μL of sperm suspension were added to each split-clutch using a pipette and then mixed thoroughly. Following stripping, females were returned to their home tanks. Fertilised eggs were left to stand for 30 min before being transferred to separate rearing tanks and maintained under common-garden conditions at 12 °C until hatching. Following hatching in spring, F1 offspring (which formed the population used in the experiment reported here) were reared under identical common-garden conditions at 12 °C until they were 6 months old (see Electronic Supplementary Material for detailed protocol).

### F1 thermal manipulation

Thermal acclimation was initiated by transferring randomly selected F1 fish from 12 °C (common-garden conditions) to 21 °C. Fish were housed in replicate tanks (two tanks per sampling time point), each holding six individuals. The water temperature in experimental tanks was increased gradually (at a rate of approximately 2–3 °C h⁻¹) until reaching 21 °C, after which it was maintained within ±0.5 °C for the remainder of the experiment. The target temperature of 21 °C reflects warm summer conditions commonly experienced by shallow freshwater systems in Scotland (Scottish Government, 2025) and so is within the thermal range encountered by the source stickleback population. Adult three-spined sticklebacks have a critical thermal maximum (CTmax) of approximately 33°C (Cowan et al., 2023), indicating that our upper treatment of 21°C represents a warm and ecologically relevant but not stressful condition. To characterize the temporal dynamics of thermal acclimation, fish were sampled after 1 (n = 12), 2 (n = 12), 4 (n = 12), 8 (n = 12), 14 (n = 12), and 21 (n = 12) days at 21 °C (see Figure 1). Sampling was terminal, so different (randomly selected) individuals were used at each time point.

**Figure 1.**
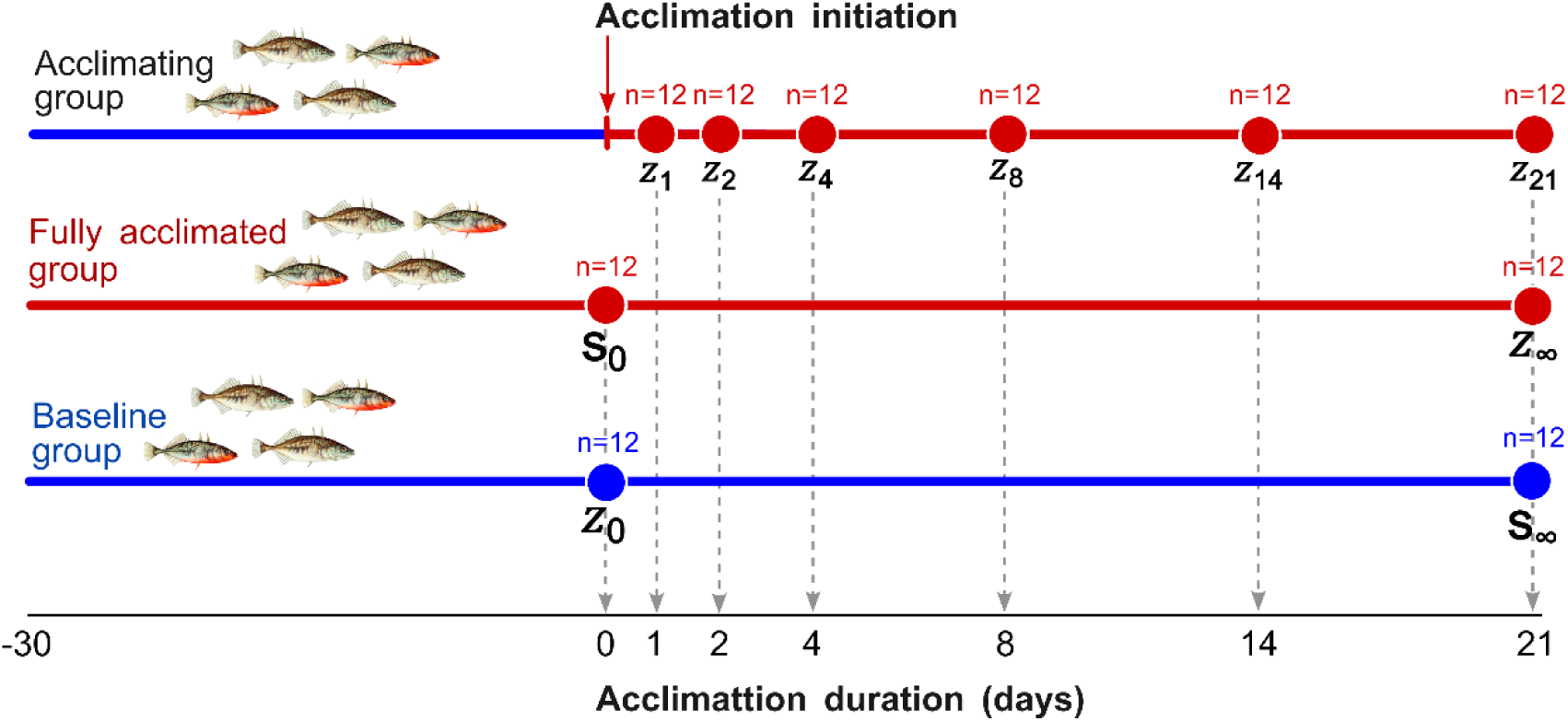
Experimental thermal acclimation scheme for F1 three-spined sticklebacks. Fish were reared under common-garden conditions at 12 °C (baseline) until winter. Thermal acclimation was initiated by transferring fish from 12 °C to 21 °C, with water temperature increased gradually at ∼2– 3 °C h⁻¹. Once 21 °C was reached, it was maintained within ±0.5 °C for the remainder of the experiment. Fish were sampled at 1, 2, 4, 8, 14, and 21 days after transfer to quantify mitochondrial trait dynamics. Two control groups were maintained throughout: baseline control (continuous 12 °C) and fully acclimated control (continuous 21 °C). Sampling points are indicated by dots and vertical shaded arrows.

Two control groups were maintained throughout the experiment: (*i*) a baseline control group held continuously at 12 °C (n = 24), and (*ii*) a fully acclimated control group transferred to 21 °C 30 days before the experimental fish (n = 24), ensuring thermal acclimation at the time of sampling. Individuals from both control groups were drawn randomly from the same F1 population as those in the main treatment group and were sampled at the beginning (day 1; n =12) and at the end (day 21; n =12) of the experimental period, which allowed us to distinguish transient acclimation dynamics from both baseline and fully acclimated mitochondrial phenotypes. All fish used in the thermal acclimation experiment were sexually immature and (having been reared under standardised lab conditions) had not previously experienced elevated temperatures.

### Tissue sampling and mitochondrial function measurements

At each sampling point, all fish within a tank were euthanised (using a benzocaine overdose of 10 mg/L) for measurements of mitochondrial function. Each culled individual was blotted dry, and its mass recorded (to 0.001g). The total length (including the caudal fin) of each fish was measured (to 0.1mm) using vernier callipers. Isolates of muscle mitochondria were prepared using a modified version of earlier protocols (Dawson and Scott, 2022). Briefly, muscle samples from the myotome were collected immediately after death and placed on ice in isolation buffer. Muscle samples were minced and gently homogenized using a Teflon-on-glass homogenizer with six strokes at 100 rpm. The resulting homogenate was centrifuged at 1000 g (10 min). The supernatant was then centrifuged at 8700 g (10 min), and resulting pellets were resuspended in in 1000 µl of storage buffer. A part of the mitochondrial preparation was kept on ice for immediate measurement of mitochondrial function, and the rest was stored at −80 °C for later enzymatic (citrate synthase) analysis (see Supplementary Material for a detailed description of mitochondrial isolation methods).

Mitochondrial function (OXPHOS and LEAK) was assessed at 21 °C using high-resolution respirometry on Oxygraph-2k systems (Oroboros Instruments, Innsbruck, Austria). All measurements were performed at the acclimation target temperature (21 °C) regardless of the fish’s current acclimation state, providing a common-temperature assay of mitochondrial capacity. Isolated mitochondrial samples were introduced into the respirometry chamber, and oxygen consumption was determined by monitoring the rate of oxygen decline in the sealed chamber after the addition of substrates (see Supplementary Material for details). Oxygen consumption in the presence of all substrates represents the maximum rate of OXPHOS, which can be used as a proxy for the capacity for mitochondrial ATP production. LEAK respiration is the oxygen consumption that is used to offset proton leak across the inner mitochondrial membrane rather than to generate ATP. The integrity of the outer mitochondrial membrane was verified as the increase in respiration after addition of exogenous cytochrome C (CytC); samples showing compromised integrity were excluded (see Supplementary Material). Respiration rates were normalised to CS activity as a marker of mitochondrial content (Larsen et al., 2012; McLaughlin et al., 2020). Mitochondrial OxCE (sometimes also referred to as OXPHOS coupling efficiency) was calculated as: OxCE = 1 − (LEAK/OXPHOS), ranging from a hypothetical minimum of 0 (all respiration as leak, indicating no ATP production despite substrate availability) to maximum of 1 (no leak; all oxygen consumption dedicated to ATP synthesis). Thus, respiration rates indicate potential metabolic capacity levels, while OxCE indicates how efficient mitochondria are at using oxygen when producing ATP (Koch et al., 2021).

### Analysis of acclimation dynamics

All analyses were conducted in R version 4.3.3 (R Core Team, 2022). To quantify the rate and magnitude of thermal acclimation in mitochondrial traits, we applied a recently developed analytical framework (Burton et al., 2022; Einum & Burton, 2022). Briefly, acclimation was conceptualised as a continuous, time-dependent relaxation process describing the approach of a phenotype toward an environmentally determined steady state following a change in temperature. Note that this quantifies the time course of acclimation dynamics, but does not attempt to determine the underlying molecular processes. For each mitochondrial trait (OXPHOS respiration, LEAK respiration), we calculated the proportional distance from the asymptotic (i.e. fully acclimated) phenotype at time t (*D_t_*) as:

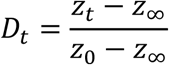

where z₀ is the mean trait value of fish maintained continuously at 12 °C (baseline control), z_∞_ is the mean trait value of fish held continuously at 21 °C (fully acclimated control), and *z_t_* is the trait value measured in fish after t days at 21 °C. *z_∞_* is therefore treated as an operational estimate of the asymptotic state rather than an absolute physiological maximum. Control group stability was assessed using linear mixed-effects models with tank and chamber ID as random effects. Neither OXPHOS nor LEAK differed significantly between the baseline and fully acclimated sampling points in either control group (Table S1). This supports the assumption that z₀ and z_∞_ represent stable boundary conditions over the experimental timescale. *D_t_* = 1 indicates no acclimation relative to baseline, and *D_t_* = 0 indicates convergence to the acclimated state. Temporal changes in *D_t_* were fitted using a nonlinear mixed-effects model with an exponential decay function:

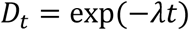

where λ is the acclimation rate constant (larger λ indicates faster acclimation), such that the rate of acclimation decelerates as traits converge on their asymptotic state. This formulation assumes first-order kinetics, such that the rate of change is proportional to the remaining distance from the asymptotic state. Models were fitted using the *nlme* R package (Pinheiro et al., 2014), with λ estimated as a fixed effect. To account for the hierarchical structure of the data we included random effects of tank and respirometry chamber ID.

Acclimation half-time (t_1/2_) was calculated as ln(2)/λ, and uncertainty in λ estimates was quantified using bootstrap resampling. Non-parametric bootstrapping was performed by resampling tanks with replacement (n = 500 iterations), preserving the hierarchical structure of the data. In each bootstrap iteration, control and acclimation datasets were resampled jointly to propagate uncertainty in both *z₀* and *z_∞_* alongside temporal observations. For each bootstrap sample, the nonlinear model was refitted and λ re-estimated. The 95% confidence intervals for λ were obtained from the 2.5th and 97.5th percentiles of the bootstrap distribution.

To verify first-order kinetics, D-values were log-transformed and the relationship between log(*D*) and time assessed using a linear mixed-effects model (*nlme* R package; Pinheiro et al., 2014); approximate linearity was taken as support for exponential acclimation dynamics. To assess whether traits differed in acclimation rate, we fitted a combined nonlinear mixed-effects model including OXPHOS and LEAK simultaneously, each with its own fixed-effect λ. The difference Δλ = λLEAK − λOXPHOS was calculated from fixed-effect estimates, with uncertainty quantified from the covariance matrix and tested using a Wald-type test.

Oxidative control efficiency (OxCE) was calculated at the individual level as 1 − (LEAK/OXPHOS) and analysed using linear mixed-effects models (*nlme* R package), with sampling day as numeric predictor, and tank and chamber ID as nested random intercepts. A Gaussian error structure was used, as OxCE values were approximately normally distributed and not concentrated near distributional bounds; results were robust to alternative implementations using a Gamma distribution (*glmmTMB* R package; Brooks et al., 2017). Because OxCE reflects the integrated functional balance between OXPHOS and LEAK rather than an independent acclimation process, it was not modelled under the first-order exponential framework. To test whether functional decoupling was detectable immediately following thermal transfer, as predicted by the differential acclimation rate hypothesis, OxCE at day 1 in transferred fish was additionally compared against the 12 °C baseline control group using a Welch two-sample t-test; a linear mixed-effects model was also applied to this contrast but is reported alongside the t-test given the limited degrees of freedom at the tank level for this specific comparison. Finally, to assess whether OXPHOS and LEAK differed in acclimation magnitude as well as rate, OxCE was also compared between the 12 °C baseline control group and the 21 °C fully acclimated control, using the same statistical approach.

### Simulation analyses

We performed simulation analyses to explore the ecological implications of trait-specific acclimation rates, using our empirically estimated λ values for OXPHOS and LEAK as inputs to a minimal dynamical model. These simulations were designed to project transient trait dynamics under minimal null model of acclimation and to evaluate how differences in λ translate into temporal mismatches between environmental fluctuations and physiological response. Trait dynamics were modelled as first-order exponential relaxation processes of the form: *D_t_* = exp(−λt). We assumed symmetric kinetics for warming and cooling phases; that is, the same λ governs both the approach to the warm-acclimated state and the return to baseline. While biological hysteresis is possible, this symmetry assumption is conservative and represents the most parsimonious null model in the absence of empirical data on recovery kinetics (cooling phase) for these traits. All trait values were expressed in normalised units, preserving empirically observed proportional differences while enabling direct comparison of temporal dynamics between traits.

We implemented two complementary scenarios. First, a step-change environmental scenario was implemented to represent a 7-day heatwave (12 °C to 21 °C for 7 days, followed by return to 12 °C), allowing traits to approach *z_∞_* during warming and return toward *z₀* during recovery (cooling phase). Second, we quantified physiological tracking ability by calculating the proportion of asymptotic acclimation achievable within a single temperature episode of a symmetrical step-change fluctuation (i.e., alternating periods of equal duration at 12 °C and 21 °C) using: 1 − exp(−λt), where t corresponds to the duration of each episode (half the total fluctuation period). This metric captures the fraction of potential physiological adjustment expressible before the environment reverses direction, with higher values indicating closer tracking and lower values indicating temporal mismatch. All simulations were implemented in R.

## RESULTS

### Empirically-derived acclimation dynamics of mitochondrial traits

Both ATP-producing capacity (OXPHOS) and non-ATP-producing respiration (LEAK) exhibited time-dependent acclimation toward the asymptotic state at 21 °C (Figure 1). Log-transformed D-values declined approximately linearly over time, with no consistent deviation from linearity at later time points, supporting the assumption of first-order exponential acclimation dynamics. For OXPHOS, the acclimation rate constant was λ = 0.139 d⁻¹ (95% CI: 0.119–0.166), corresponding to a half-time of 4.95 days. LEAK respiration acclimated more rapidly, with λ = 0.252 d⁻¹ (95% CI: 0.208–0.315) and a half-time of 2.75days (Figure 2). The log-linear transformation of D-values confirmed that acclimation was consistent with first-order kinetics. A combined nonlinear mixed-effects model including both OXPHOS and LEAK respiration revealed that LEAK acclimated significantly faster than OXPHOS (Δλ = 0.094 ± 0.039 d⁻¹, *p* = 0.017), corresponding to a ∼1.8-fold difference in acclimation rate and a ∼2.2-day difference in half-time.

**Figure 2.**
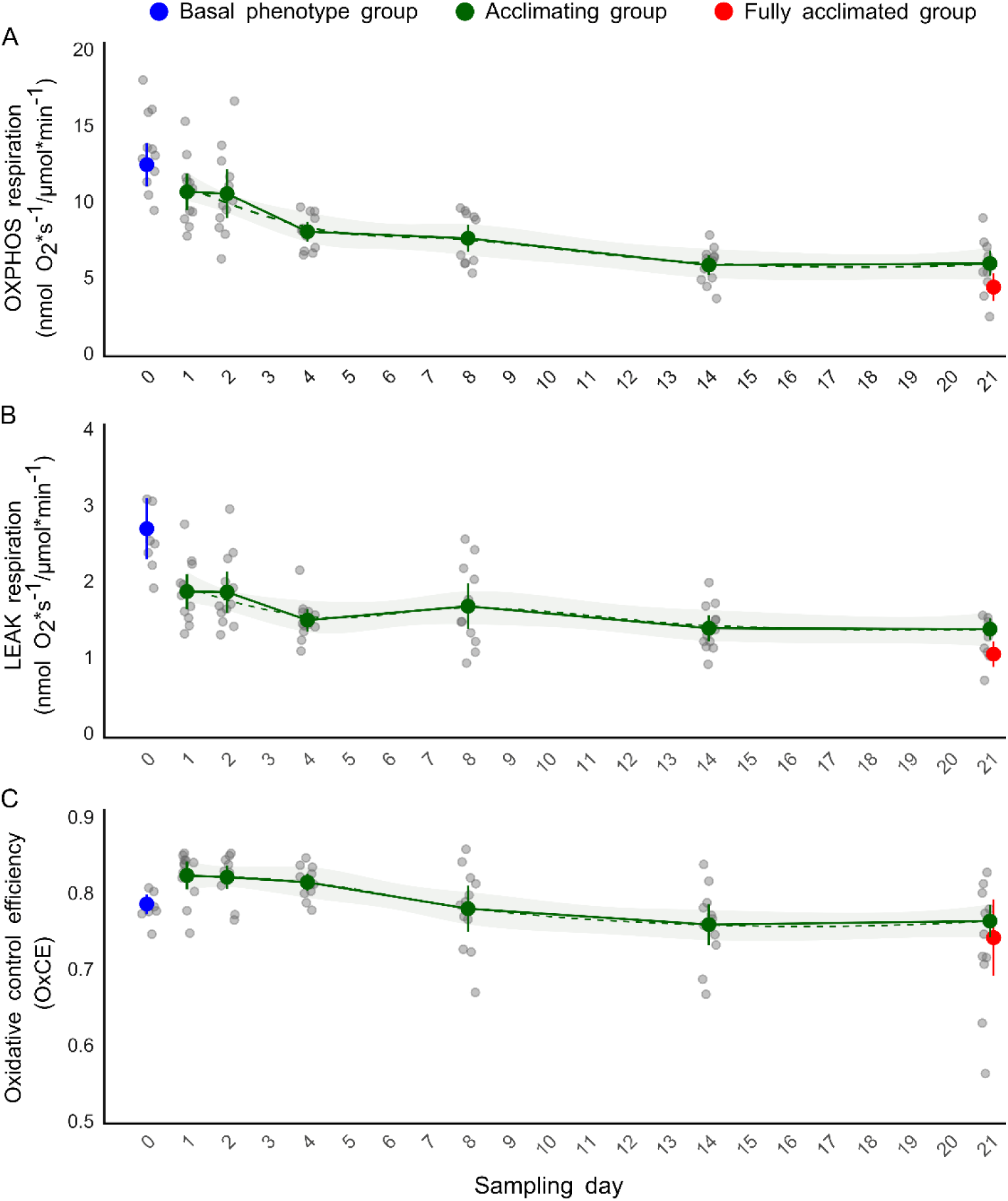
Temporal changes in mitochondrial respiratory parameters in fish transferred from 12 °C to 21 °C. (A) OXPHOS respiration; (B) LEAK respiration; (C) Oxidative control efficiency, OxCE. Blue dots represent the 12 °C control group (day 0; n=12), red symbols represent the 21 °C fully acclimated group (day 21; n =12), and green symbols represent the transferred group sampled during the 21-day acclimation period. For each sampling day, points are means ± 95% CIs; raw data are shown as grey points (jittered for visibility); n=12. The green solid line connects the means of the transferred groups, while the green dashed line shows the model prediction (with 95% CIs) for the transferred group over time.

To assess whether OXPHOS and LEAK differed in acclimation magnitude as well as rate, we compared OxCE between the 12 °C baseline and 21 °C fully acclimated control groups. OxCE did not differ significantly between groups (0.785 ± 0.005 vs. 0.741 ± 0.026; t = 1.66, df = 11.8, *p* = 0.122), indicating that OXPHOS and LEAK changed by similar proportional magnitudes across the full acclimation trajectory. Within the transferred group, OxCE was significantly higher at day 1 than in the 12 °C baseline controls (0.823 ± 0.009 vs. 0.785 ± 0.005; t = 3.61, df = 16.9, *p* = 0.002), consistent with an immediate functional mismatch arising from the faster initial adjustment of LEAK relative to OXPHOS. OxCE subsequently declined progressively over the acclimation period (estimate = −0.0035 ± 0.00074, *p* < 0.001).

### Model simulations of impact of differential acclimation rates

Under a simulated 7-day heatwave, OXPHOS was slower to reach its asymptotic state than was LEAK during both warming and cooling phases, resulting in a multi-day mismatch between traits. This was especially pronounced during the recovery phase after the heatwave had ended (Figure 4A). OXPHOS was therefore further from its acclimated state for a greater proportion of the time than was LEAK.

**Figure 3.**
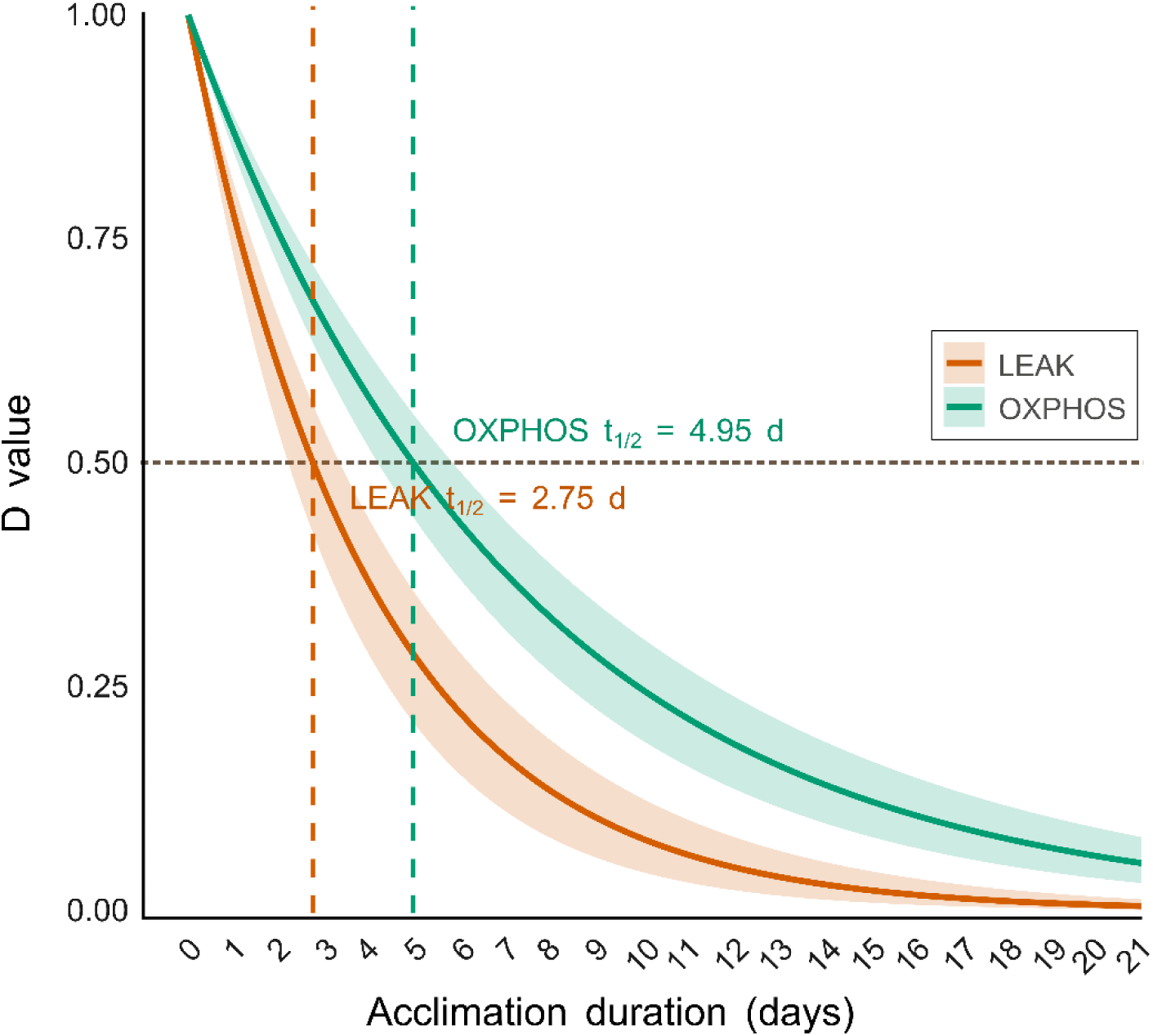
Rates of phenotypic plasticity for OXPHOS and LEAK respiration inferred from temporal changes in *D*, the proportion of the full plastic response remaining following a shift to a new thermal environment (compared to the fully acclimated phenotype). Solid lines represent model predictions for oxidative phosphorylation capacity (OXPHOS; green) and proton leak (LEAK; orange), with shaded areas indicating 95% CIs. Vertical dashed lines denote the estimated half-times (*t*_1/2_), defined as the time required for *D* to decrease to 0.5 (horizontal dashed line), corresponding to 50% completion of the acclimation response.

**Figure 4.**
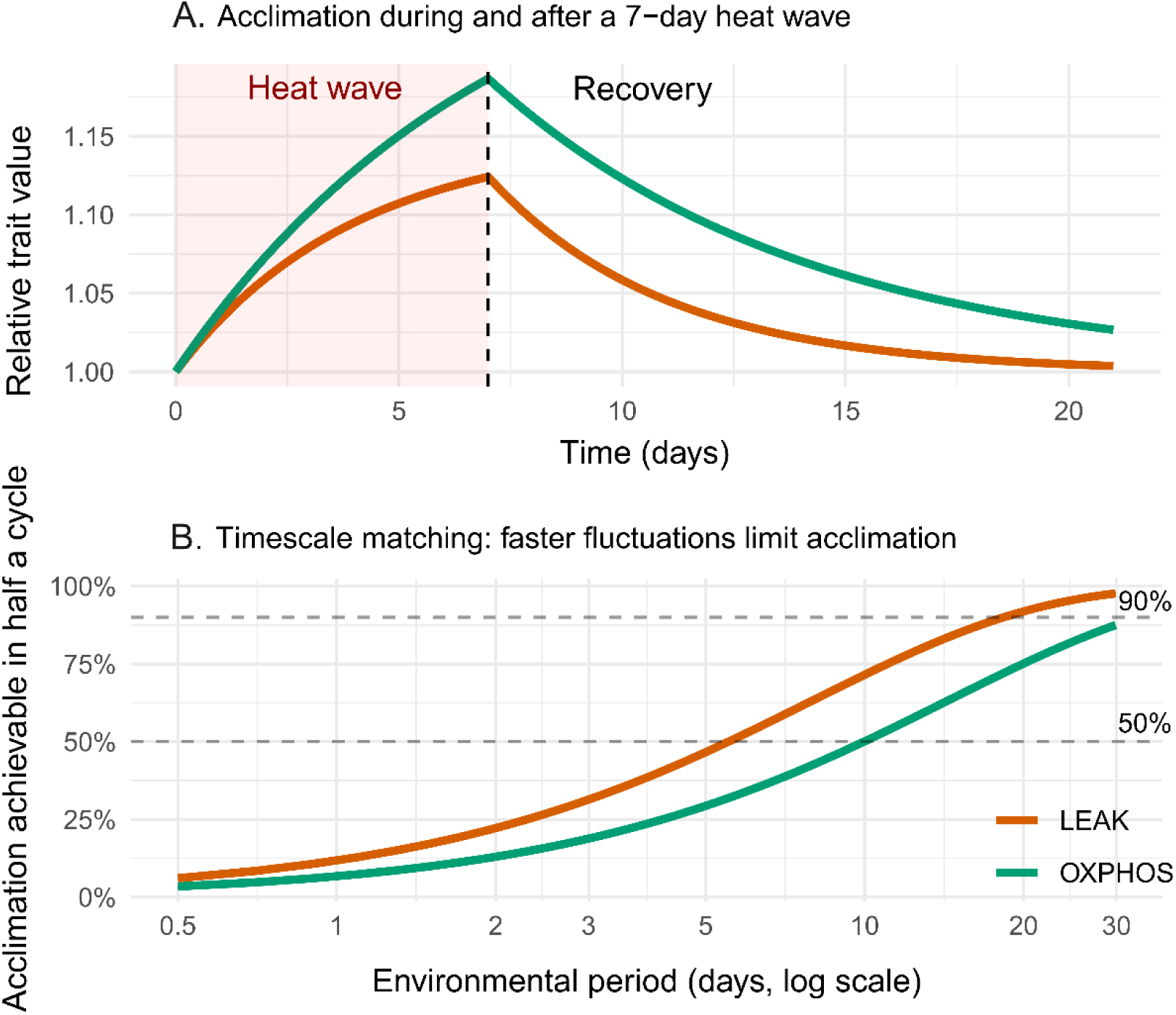
Consequences of differential acclimation rates for environmental tracking. Simulations are based on our observed acclimation rate constants (λ) for OXPHOS (0.139 d⁻¹) and LEAK (0.252 d⁻¹) respiration. **A)** Acclimation dynamics during and after a 7-day heat wave (from 12 °C to 21 °C and back). The shaded red area indicates the heat wave. Solid lines show the relative trait values (baseline = 1.0 at 12 °C; fully acclimated at 21 °C = 1.3 for OXPHOS, 1.15 for LEAK). OXPHOS (green) warms up and recovers more slowly than LEAK (orange), resulting in a longer period of suboptimal mitochondrial state. **B)** Timescale-matching analysis: the proportion of full acclimation achievable as a function of the period of a symmetrical step-change temperature fluctuation. The metric reflects the fraction of asymptotic acclimation attainable within each warm (or cold) episode before the temperature reverses. Dashed lines indicate 50% and 90% acclimation thresholds.

The timescale-matching analysis revealed strong rate-dependent constraints on acclimation expression (Figure 4B). OXPHOS achieved less than 50% of its asymptotic response under fluctuation periods of ≤10 days, and less than 25% under periods of ≤5 days. In contrast, LEAK reached 50% acclimation within approximately 5-day fluctuation periods, and achieved greater than 75% acclimation under 10-day periods. These patterns were also apparent under stochastic, autocorrelated environmental forcing (Figure S1), with LEAK tracking environmental variation more closely than OXPHOS across all simulated regimes.

## DISCUSSION

Our results show that mitochondrial thermal plasticity is trait-specific in rate, and that such heterogeneity is a primary source of transient functional mismatch between mitochondrial components. LEAK respiration adjusted significantly faster than OXPHOS following thermal transfer, yet both traits converged toward a similar coupling efficiency at full acclimation, as indicated by the absence of a significant difference in OxCE between the 12 °C baseline and 21 °C fully acclimated control groups. This suggests that although OXPHOS and LEAK differ in their absolute asymptotic values, their ratio is preserved across thermal states, and the transient decoupling observed during acclimation reflects kinetic heterogeneity rather than a permanent shift in the functional relationship between the two processes. The faster initial adjustment of LEAK relative to OXPHOS produced an immediate elevation in OxCE from the first day of transfer, followed by a progressive decline as OXPHOS approached its asymptote, a temporal pattern only detectable through time-resolved rather than endpoint-only studies.

Although the mechanistic basis of these rate differences was not directly assessed, the observed kinetics are consistent with known regulatory differences in mitochondrial architecture. OXPHOS depends on coordinated changes in the abundance of respiratory-chain proteins, the activity of mitochondrial complexes and mitochondrial content (Hroudová & Fišar, 2013; Kadenbach, 2021). In contrast, proton leak (LEAK) is more directly influenced by the activity of anion carriers in the inner mitochondrial membrane such as uncoupling proteins (UCPs) and adenine nucleotide translocase (ANT) (Bertholet and Kirichok, 2021; Brand et al., 2005; Brookes et al., 1998; Divakaruni and Brand, 2011; Fontaine et al., 1996). One possibility is that slower acclimation of OXPHOS reflects its reliance on mitochondrial biogenesis, electron transport chain assembly, and enzyme turnover, which may require coordinated transcriptional and structural changes over longer timescales, whereas the rate of proton leak, being dependent on the activity of existing molecules, can be adjusted relatively quickly. The kinetic mismatch between LEAK and OXPHOS also transiently elevated OxCE above its fully acclimated level, meaning a temporary increase in the efficiency with which oxygen was used by the mitochondria to generate ATP when fish were first exposed to the higher temperature. This raises the question of why this measure of mitochondrial efficiency would be lower in acclimated animals than in those first exposed to a thermal challenge. The explanation may lie in the cost of having a low LEAK relative to OXPHOS, likely through an increased rate of ROS production (Miwa and Brand, 2003; Salin et al., 2012; Salin et al., 2015).

Our results align with a growing body of work suggesting that the rate of expression of phenotypic plasticity is constrained and highly variable across taxa, traits, and environmental conditions. Comparative analyses have shown that the acclimation time for temperature tolerance may range from less than a day (20 h for amphibians) to 6 days for crustaceans (Einum and Burton, 2022; Einum and Burton, 2025). In some cases, the extent to which thermal tolerance responds to temperature change is negatively correlated with the rate of acclimation, suggesting trade-offs between the magnitude and speed of adjustment (Burton & Einum, 2024). Time-course experiments show that thermal acclimation is inherently dynamic in fish species, including the three-spined stickleback (De Bonville et al., 2024). Our results extend this framework by showing that rate heterogeneity can arise within a single subcellular system, suggesting that temporal constraints are embedded even within tightly integrated physiological processes. The time course of acclimation can also be characterised by τ = 1/λ (Dupont et al., 2024), which quantifies the delay in physiological adjustment: traits with larger τ spend longer in a mismatched state following an environmental shift. The ∼1.8-fold difference in λ between LEAK and OXPHOS therefore corresponds to a proportional difference in adjustment delay, meaning OXPHOS tracks shorter-duration thermal events less effectively than LEAK, a constraint with direct ecological relevance given the timescales of temperature variability in shallow freshwater systems.

At the ecological level, heterogeneity in the rate of mitochondrial acclimation will create mismatches between subcellular function and environmental state during thermally variable periods. Under a simulated 7-day heatwave, OXPHOS lagged behind LEAK during both warming and cooling phases, producing a multi-day divergence in mitochondrial state. This means that even modest differences in acclimation half-time (∼2.2 days) between traits can scale into ecologically meaningful temporal offsets between the processes that generate ATP and those that generate ROS as the environmental temperature fluctuates. The timescale-matching analysis further showed that OXPHOS achieved less than 50% of its asymptotic response when the period between temperature reversals was 10 days or less. This indicates a real constraint directly relevant to thermal dynamics in shallow freshwater systems, where temperatures can shift by more than 10 °C within a few days (Morash et al., 2021; Sinokrot and Stefan, 1993). These timescales are also consistent with the duration of natural heatwave events in the temperate zone. The consistency of these patterns under stochastic environmental forcing (Figure S1) further supports the interpretation that differences in acclimation rate structure how physiological traits track temporally variable environments.

We note that our estimates of the intrinsic response rate λ were derived under controlled laboratory conditions with a stepwise temperature change. Consequently, absolute values of acclimation rate may differ under stochastic and ecologically realistic thermal regimes. Our simulations assume a linear, first-order acclimation process with a constant λ, symmetric responses to warming and cooling, and no explicit energetic or regulatory constraints. This framework was appropriate given the current level of understanding of these processes, but it is possible that real biological systems exhibit nonlinear, state-dependent, or multi-phase dynamics when multiple interacting processes contribute to observed traits. The mechanistic contributors to the observed rate differences, including mitochondrial biogenesis, enzyme turnover, and membrane lipid composition, were not directly measured and remain to be tested empirically. Future studies combining transcriptomic and lipidomic approaches with time-resolved respirometry would allow these regulatory hypotheses to be evaluated directly.

The finding that the rate of acclimation may be negatively linked to the capacity for acclimation (Burton and Einum, 2025; Einum and Burton, 2025) suggests a general constraint linking structural complexity to temporal responsiveness. Such constraints may become increasingly relevant under climate change, where increased thermal variability and more frequent extremes may amplify the importance of acclimation rate, potentially causing slower traits to act as bottlenecks even when plastic capacity is sufficient (Dupont et al., 2024). In this context, the slowest acclimation rate among an organism’s physiological traits would emerge as a key constraint on its ability to track environmental variability, rather than simply representing a secondary property of plasticity. Identifying which traits occupy this rate-limiting position, and whether acclimation rate itself shows heritable variation, represents an important and underexplored frontier for predicting population-level responses to climate change.

In conclusion, mitochondrial plasticity is temporally structured, with component traits adjusting at different rates despite converging toward a preserved functional balance at full acclimation. These asynchronous dynamics generate transient mismatches detectable only through time-resolved study designs, with direct implications for bioenergetic efficiency and oxidative stress exposure during thermal transitions. Because environmental change operates across multiple temporal scales while physiological adjustment proceeds with trait-specific delays, acclimation rate (not merely acclimation capacity) shapes which thermal fluctuations are effectively tracked, and which leave organisms transiently mismatched to their environment.

## Authors’ contributions

F.R.-R.: conceptualization, data curation, formal analysis, funding acquisition, investigation, methodology, project administration, software, visualization, writing—original draft; P.M.: conceptualization, funding acquisition, methodology, project administration, resources, supervision, writing—review and editing; N.B.M.: conceptualization, funding acquisition, methodology, project administration, resources, supervision, writing— review and editing. All authors gave final approval for publication and agreed to be held accountable for the work performed therein.

## Acknowledgements

We thank Darryl McLennan for assistance with fish collection, husbandry, and guidance on in vitro fertilization procedures. We are also grateful to Caroline Millet and Neal J. Dawson for their advice on laboratory analyses.

